# Investigating how cell-cell communication impacts human iPSC proliferation and apoptosis

**DOI:** 10.64898/2026.12.15.774186

**Authors:** Hanrui Zhu, Mark Z Hemmings, Henrietta Odiwa, Rebecca J Noort, Robert T Flemmer, Jessica L Esseltine

**Author notes:** To whom correspondence can be addressed.

## Abstract

Human pluripotent stem cells are a valuable tool for both developmental research and personalized regenerative medicine. Stem cells use cellular communication to regulate several essential processes such as differentiation, proliferation, and death. Direct cell-cell communication can be facilitated through connexin-mediated gap junction intercellular communication (GJIC). The prototypical gap junction protein, Cx43, has been shown to play key roles in stem cell reprogramming and differentiation. Here we investigate the role of Cx43 in human induced pluripotent stem cell (iPSC) proliferation and apoptosis. Immunofluorescence confocal microscopy revealed that Cx43-deficient iPSCs can physically interact with wild type iPSCs, proliferate and undergo apoptosis at similar rates. We also find associations between Cx43 and other junctional proteins in iPSCs. Treating human induced pluripotent stem cells (iPSCs) with the well-tolerated gap junction blocker, carbenoxolone (CBX), inhibits GJIC within 5 minutes and initiates iPSC apoptosis within one hour. Cx43 is significantly downregulated after only two hours of CBX exposure, while several other connexin isoforms were upregulated, indicating an element of compensation. Interestingly, other junctional proteins including claudins, cadherins and tight junction proteins appeared to be unaffected by CBX exposure.

## Introduction

Cell communication is the process by which a cell can affect the behavior and fate of neighboring cells through signal transduction. This communication ensures that cells can interact with each other and their environment to preserve cell homeostasis, maintain tissue structure and facilitate organ function^1^. Cellular junctions are essential for enabling cellular communication and preserving tissue integrity. There are four types of cellular junction, adherens junctions, desmosomes, tight junctions and gap junctions. Together, these cellular junctions play critical roles in maintaining cell and tissue polarity, facilitating cell-cell communication, and enabling cell-extracellular matrix interactions^2^. Gap junctions specifically, are expressed in most mammalian cells and tissues and link two adjacent cells to allow the direct passage of small particles that less than 1kDa^3^. This process of direct cell-cell communication, termed Gap Junctional Intercellular Communication (GJIC), is facilitated by the Connexin (Cx) family of proteins. GJIC helps to maintain cell homeostasis, regulate the cell cycle, including cell growth, differentiation and death, and coordinate cell-cell electrical coupling^4^. The importance of connexins in human health is exemplified by the nearly dozen distinct congenital diseases caused by heritable mutations in various connexin genes^5^.

Stem cells are unspecialized cells that can self-renew and differentiate into other cell types ^6^. Like other cells, stem cells engage in continuous communication to coordinate their behavior and fate. GJIC plays a key role in stem cell pluripotency, fate specification, proliferation and death and human pluripotent stem cells express up to 18 connexin isoforms at the transcript level, including the prototypical connexin 43 (Cx43)^7,8,9,10^. Despite being widely tolerated across cell and tissue types, the broad-spectrum gap junction blocker carbenoxolone (CBX) induces apoptosis in mouse embryonic stem cells and human iPSCs^8,11^. Here we followed up on potential mechanisms behind this CBX-induced iPSC cell death. Western blot, immunofluorescence and co-immunoprecipitation demonstrated that Cx43 can interact with, or influence the expression of other junctional proteins including adherens junction, tight junction and desmosomal proteins. GJIC was inhibited within the first five minutes of carbenoxolone treatment, iPSC apoptosis was triggered within 40 minutes and Cx43 was significantly downregulated after only two hours of CBX exposure. Cx43-deficient cells retain the ability to physically interact with wild type cells and co-culturing resulted in similar proportions of GJIC-competent and deficient cells. Through understanding how connexin-mediated cell-cell communication affects cell survival and apoptosis, we can help shed light on how these important processes may be regulated during iPSC reprogramming and cell fate specification, as well as how altered intercellular communication impacts cellular behaviour.

## Materials and Methods

### Human iPSC culture

Female control and Cx43 knockout iPSCs were obtained through a material transfer agreement from the Laird lab at Western University (London, Canada). The male Cx43-GFP iPSCs were created by the Allen Institute for Cell Science (Seattle, USA) and purchased from the Coriell Institute for Medical Research (#AICS-0053-16iPSC; Camden, USA). iPSCs were cultured in a humidified cell incubator at a constant temperature of 37°C with 5% CO_2_. iPSCs received daily feeding by either Essential 8 (Cat# A1517001, ThermoFisher Scientific, Waltham, Massachusetts, US) or the mTeSR plus media (Cat# 100-0276, Stem Cell Technologies, Vancouver, British Columbia, CA). Healthy iPSC colonies display a round shape, large size and distinct edge. Cells are tightly packed, showing prominent nucleoli and exhibit a high nucleus to cytoplasmic ratios^12^. iPSCs were routinely passaged as cell clumps, by incubating with 0.05 mM EDTA (Cat# AM9260G, ThermoFisher Scientific) in D-PBS until visible gaps appeared in the colonies. Cells were scraped off the dish using a plastic cell scraper and cell clumps were passaged at a 1:6 ratio and transferred to the new Geltrex-coated plate (1:100) (Cat# A1413302, ThermoFisher Scientific).

For single cell passaging, cells were incubated at 37°C with Stem Pro Accutase (Cat# A1110501, ThermoFisher Scientific) and pipetted up and down to break small clumps into single cells. Cells were resuspended in Essential 8 media with 10 µM Y-27632 (ROCKi) (Cat# 1254, Tocris, Oakville, Ontario, CA).

### GJA1 Knockout using CRISPR-Cas9

iPSCs were dissociated into single cells by Accutase, and resuspended in Single-Cell Plating Medium (10% CloneR2^TM^ (Cat# 100-0691, Stemcell Technologies, Vancouver, British Colombia, CA) in mTeSR Plus). The CRISPR/Cas9 ribonucleoprotein (RNP) complex (12 µM sgRNA 5’-GTACCACTGGATCAGCAAGA-3’ (Cat# 429422589, Integrated DNA Technologies, Coralville, Iowa, US), 2 µM Cas9 protein (Cat# A50574, ThermoFisher)) were diluted in Resuspension Buffer R (Cat# MPK1096R, ThermoFisher). One million cells were electroporated using the Neon® instrument (Cat# MPK1025, ThermoFisher). After electroporation, cells were plated at clonal density (50 cells/cm^2^) on Geltrex pre-coated plate and fed mTeSR plus until the clones were ready for screening. Isolated colonies were picked and *GJA1* knockout was confirmed via Western blot analysis. Potential *GJA1-/-* cones were checked for common chromosomal abnormalities using the hPSC Genetic Analysis Kit (Cat# 07550, STEMCELL Technology) as per the manufacturer’s instructions.

### Carbenoxolone Treatment

Four hours prior to drug treatment, iPSCs were fed with fresh Essential 8 media to prevent gap junction protein deficiency resulting from cell starvation. iPSCs were treated with 100µM of the broad-spectrum gap junction blocker Carbenoxolone (CBX; Cat# 18240-1, Cedarlane, Burlington, Ontario, CA) for 0-5 hours. After treatments, CBX was aspirated, and cells were washed with PBS twice and collected or fixed for further experiments.

### Scrape Loading Dye Transfer

Live cells were treated with 100 μM CBX for 0-15 minutes. Cells were washed with Hanks balanced salt solution (HBSS) (pH 7.2) (311-511-CL, Wisent) and 8-10 scratches were made via a scalpel. Gap junction-permeable Lucifer Yellow, gap junction-impermeable sulfodextran Rhodamine B and nuclei stain Hoechst 33342 were diluted in Essential 8 and added to cells for 10 minutes in at 37⁰C in a humidified cell culture incubator. Cells were washed 3 times with HBSS and fixed with 10% normal buffered formalin (pH 7.13) (Cat# CA71007-344, VWR, Radnor, Pennsylvania, US) at room temperature for 30 minutes. Cells were imaged by using the Zeiss AxioObserver A1 (Carl Zeiss Microscopy, Jenna, Germany) that carries a Zeiss AxioCam MRm camera (Carl Zeiss Microscopy) equipped with a 10x objective lens. The distance of Lucifer yellow transferred were measured using ImageJ from the edge of the scrape to the end of the Lucifer yellow fluorescence.

### Immunofluorescence confocal microscopy

Cells were fixed with 10% normal buffered formalin at room temperature for 30 minutes. Fixed cells were stained with primary and secondary antibodies for one hour at room temperature or overnight at 4°C. Antibodies are listed in Table 1. Coverslips were mounted using Mowiol 4-88 (Cat# 81381, Sigma-Aldrich) and 1,4-Diazabicyclon [2.2.2] octane (DABCO) (Cat# D0314, TCI America, Portland, Oregon, US). Samples were imaged using the Olympus Fluoview FV10i-W3 confocal microscope (Olympus, Tokyo, JPN) equipped with a 60x/1.2 NA and 10x/0.4 NA water immersion objective lens. Hoechst 33342 was visualized using a 405 nm laser, AlexaFluor 488 was visualized using a 473 nm laser, AlexaFluor 555 was visualized using a 559 nm laser, and AlexaFluor 647 was visualized using a 635 nm laser. Images were analyzed by Fiji software ^13^. To analyze protein colocalization, a Fiji plugin, JACoP was used to determine Mander’s coefficient values. Threshold of the images were determined based on minimum background noise. The coefficient value indicates the overlay of the different florescent signals.

**Table 1.** Antibodies and stains used for in this study.

| Marker | Supplier | Catalog # | Flow Cytometry | IF | Western Blot |
|---|---|---|---|---|---|
| β-catenin | Santa Cruz | sc-7963 |  | 1:200 | 1:1000 |
| Cleaved Caspase 3 | BD Pharmingen | 559565 |  | 1:500 | 1:5000 |
| CLDN6 | Cell signaling Technology | 62831 |  | 1:1000 | 1:1000 |
| Connexin 43 | Sigma-Aldrich | C6219 | 1:4000 | 1:1000 | 1:1000 |
| DSG2 | Cell signaling Technology | 88970 |  | 1:500 | 1:1000 |
| E-cadherin | Cell signaling Technology | 14472 |  | 1:300 | 1:1000 |
| GAPDH | ThermoFisher, | 33-910 |  |  | 1:500 |
| ZO1 | ThermoFisher | 33-910 |  | 1:500 |  |
| Hoechst 33342 | ThermoFisher | H3570 |  | 1:500 |  |
| Goat anti mouse AlexaFluor<sup>TM</sup>555 | ThermoFisher | A11001 |  | 1:500 |  |
| Donkey anti Rabbit AlexaFluor<sup>TM</sup>555 | ThermoFisher | A31572 | 1:3000 | 1:500 |  |
| Donkey anti Rabbit AlexaFluor<sup>TM</sup>647 | ThermoFisher | A31573 |  | 1:500 | 1:5000 |
| Goat anti Rabbit AlexaFluor<sup>TM</sup>488 | ThermoFisher | A11001 |  | 1:500 | 1:5000 |
| Goat anti Rabbit AlexaFluor<sup>TM</sup>647 | ThermoFisher | A31572 |  | 1:500 |  |
| Goat anti Rabbit HRP | Cell Signaling Technology | 7074 |  |  | 1:5000 |
| Goat anti Mouse HRP | Invitrogen | 31430 |  |  | 1:1000 |
| Phalloidin AlexaFluor<sup>TM</sup>647 | Cell Signaling Technology | 8940 |  | 1:500 |  |
| Zombie dye | BioLegend | 423101 | 1:500 |  |  |

### Co-immunoprecipitation, SDS-PAGE and Western Blotting

Cells were lysed with cold lysis buffer (50 mM tris HCl pH 8, 150 mM NaCl, 0.1% triton X-100, 0.02% NaN_3_, 10 mM NaF and 1 mM NaVO_4_, 100 µM leupeptin and 2 µg aprotinin. Soluble protein concentration was determined using the Pierce BCA protein kit (Cat# PI23225, ThermoFisher). A total of 500 µg of protein was diluted in 500 µl of PBS and then incubated with 2 µg of primary antibodies overnight at 4°C. The following day, the cell lysate was rotated with 20 µl of Dynabeads^TM^ protein A (Cat# 10001D, Invitrogen) at 4°C for 1 hour. The proteins immunoprecipitated by the Dynabeads were collected and pelleted using the Magnetic Separation Rack (BioLab inc, Lawrenceville, GA, US). Proteins were separated via sodium dodecyl-sulfate polyacrylamide gel electrophoresis (SDS-PAGE) on a 7.5% polyacrylamide gel (Acrylamide, Cat# EC-890, National Diagnostics, California, US). After gel electrophoresis, protein was transferred from gel to a 0.45 um nitrocellulose membrane (Cat#1620115, BioRad)

Membranes were incubated in primary and secondary antibodies prepared in 3% milk powder (Carnation®) in TBS-T pH 7.6 (15.2 mM tris HCl, 46.2 mM Tris base, 150 mM NaCl and 0.1% Tween 20 (Cat# BP337100, Fisher Scientific)). Antibodies used for Western blot are detailed in Table 1. The secondary antibodies were removed, and membranes were washed with TBS-T three times for 5 minutes prior to visualization via the BioRad ChemiDoc system (Cat# 17001401). For HRP-conjugated secondary antibodies, additional Clarity Western ECL Substrate (Cat#1705061, BioRad) was employed to enable the HRP enzyme to react with the HRP substrate luminol and emit light. Samples were normalized to the housekeeping protein, GAPDH and quantitatively analyzed using Fiji.

### Quantitative Reverse-Transcription Polymerase Chain Reaction (qPCR)

Total cell RNA was extracted using the Purelink^TM^ RNA Mini Kit (Cat# 12183025, ThermoFisher Scientific) and 500 ng of RNA was reverse transcribed into complementary DNA (cDNA) via the High-Capacity cDNA Reverse Transcription Kit (Cat# 4368814, ThermoFisher Scientific). Quantitative reverse transcriptional-polymerase chain reaction (RT-qPCR) analysis was run by a ViiA^TM^ 7 (Applied Biosystems) by using intercalating dye technology (ssoAdvanced SYBR green supermix) (Cat# 1725274, BioRad). Primers are detailed in Table 2.

**Table 2.**
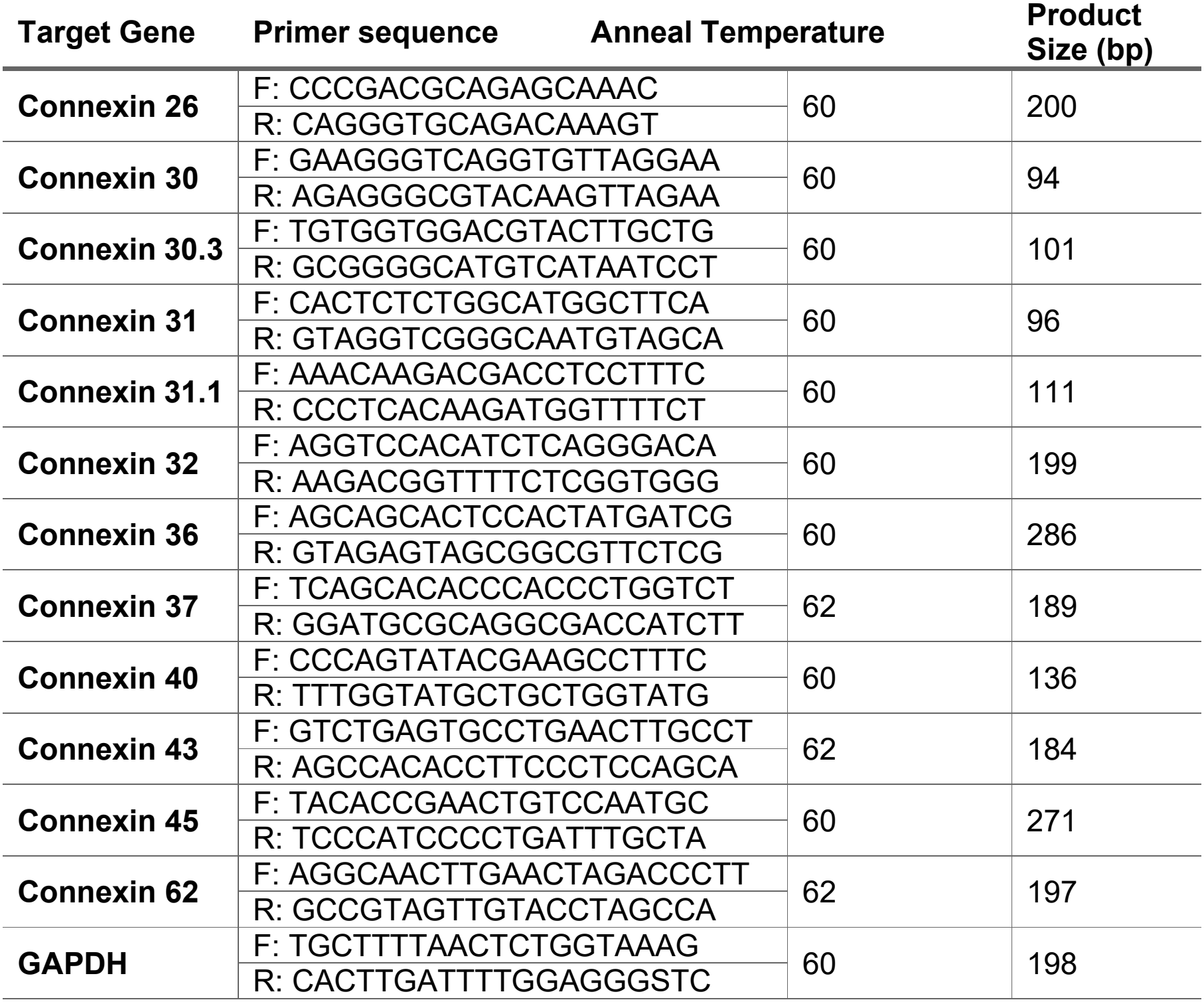
Primer Sequences for RT-qPCR Analysis.

### Cell Competition Assay

Confluent iPSCs were dissociated to single cells and resuspended in Essential 8 media with 1 uM Y-27632 (ROCKi). An equal number of cells from the two cell sublines were mixed and plated on Geltrex pre-coated plate at a density of 35,000 cells/cm^2^. During the co-culture, cells were maintained and passaged as clumps for 2 more rounds when they reached confluence. To continually track the fluctuations in cell numbers among different cell sublines, cells were collected for flow cytometry at the following timepoints: “Passage 0, Day 0 (P0-D0)” to confirm two cell sublines were mixed at same ratio, “Passage 0, Day 1 (P0-D1)” to ensure different sublines’ single cells attached and survived in similar ratio, and “Passage 0, Day 5 (P0-D5)”, “Passage 1, Day 5 (P1-D5)” and “Passage 2, Day 5 (P2-D5)” to evaluate whether cells exhibit changes in numbers under co-culture conditions, indicating potential competition.

### Flow cytometry

Live single cells were incubated with Zombie^TM^ viability dye to differentiate live cells (unstained) with dead or dying cells (stained). After viability staining, cells were fixed in 10% normal buffered formalin and permeabilized using 0.1% TritonX-100 and 1% BSA in PBS. Fixed and permeabilized cells were incubated in primary antibodies and secondary antibodies as shown in 1. Cells were analyzed with the Beckman Coulter CytoFLEX (Beckman Coulter, Inc., IN 46268, US) flow cytometer. The following lasers were used to excite the fluorophores: Zombie Aqua (405 nm laser); Alexa Fluor 647 (638 nm laser). The results were analyzed using FlowJo v10.8.1. Several controls, including the unstained control, fluorescence-minus-one (FMO) controls, single color compensation controls that use UltraComp compensation beads (Cat# 01-2222-43, ThermoFisher) and secondary only controls to ensure result accuracy and avoid fluorescence spillover.

### Statistical Analysis

Graph Pad Prism v.8. Graphs was used to visualize and analyze the data. Data are presented as ± the standard error of the mean (SEM). Statistical analysis involves a paired Student’s t-test when there are two groups while three or more samples were compared using an analysis of variance (ANOVA) followed by a Tukey’s multiple comparisons test. n.s., no significant; ∗p < 0.05, ∗∗∗p < 0.001, ∗∗∗∗p < 0.0001.

## Results

### Cx43 knockout iPSCs exhibit similar proliferation and CBX-induced apoptosis to wild type

We used our previously published *GJA1-/-* (Cx43 knockout) iPSCs that were generated using CRISPR technology^8, 9^. Here we also created a second Cx43 knockout cell line to confirm our results across multiple cell lines and different sexes (**Figure 1A**).To assess whether the absence of Cx43 impacts iPSC proliferation, the growth rates of both control and Cx43 deficient iPSCs were evaluated. One day after plating, there were 2.82 ± 0.34*10^4^ control cells/cm^2^ and 3.47 ± 0.69*10^4^ Cx43-deficient cells/cm^2^. By day 3, the numbers increased to 2.4 ± 0.61*10^5^ control cells/cm^2^ and 2.47 ± 0.55*10^5^ Cx43-/- cells/cm^2^ (**Figure 1B**). To better understand how gap junction-competent and deficient cells interact and proliferate in culture, we co-cultured control and Cx43-/- iPSCs together. Immunofluorescence confocal microscopy revealed that control and Cx43-deficient cells are able to successfully integrate within one iPSC colony and physically interact with each other (**Figure 1C**). This integration and physical interaction indicates that although Cx43-deficient cells are no longer coupled via gap junctions, these two cell lines could continue to influence each other through other physical competition, signaling through other junctional proteins or paracrine signaling. To determine whether the two cell lines survive and proliferate in co-culture, control cells and Cx43-deficient cells were mixed as single cells in a 1:1 ratio under both low density (3.5*10^4^ cells/cm^2^) and high density (7*10^4^ cells/cm^2^) conditions. The co-culture was maintained for 10 days, and the numbers of Cx43 positive and negative cells were monitored by flow cytometry (**Figure 1D**). We expected that if one cell line displayed an advantage, that line would outcompete and dominate the co-culture over time. Flow cytometry after 10 days of co-culture revealed that the percentage of Cx43 positive control cells did not significant change (p > 0.05) in either the high- or low-density culture (**Figure 1E, F**). Therefore, Cx43-deficient iPSCs exhibit similar proliferation rates to control, and are able to integrate with and keep pace with control iPSC cells in mixed colonies.

**Figure 1.**
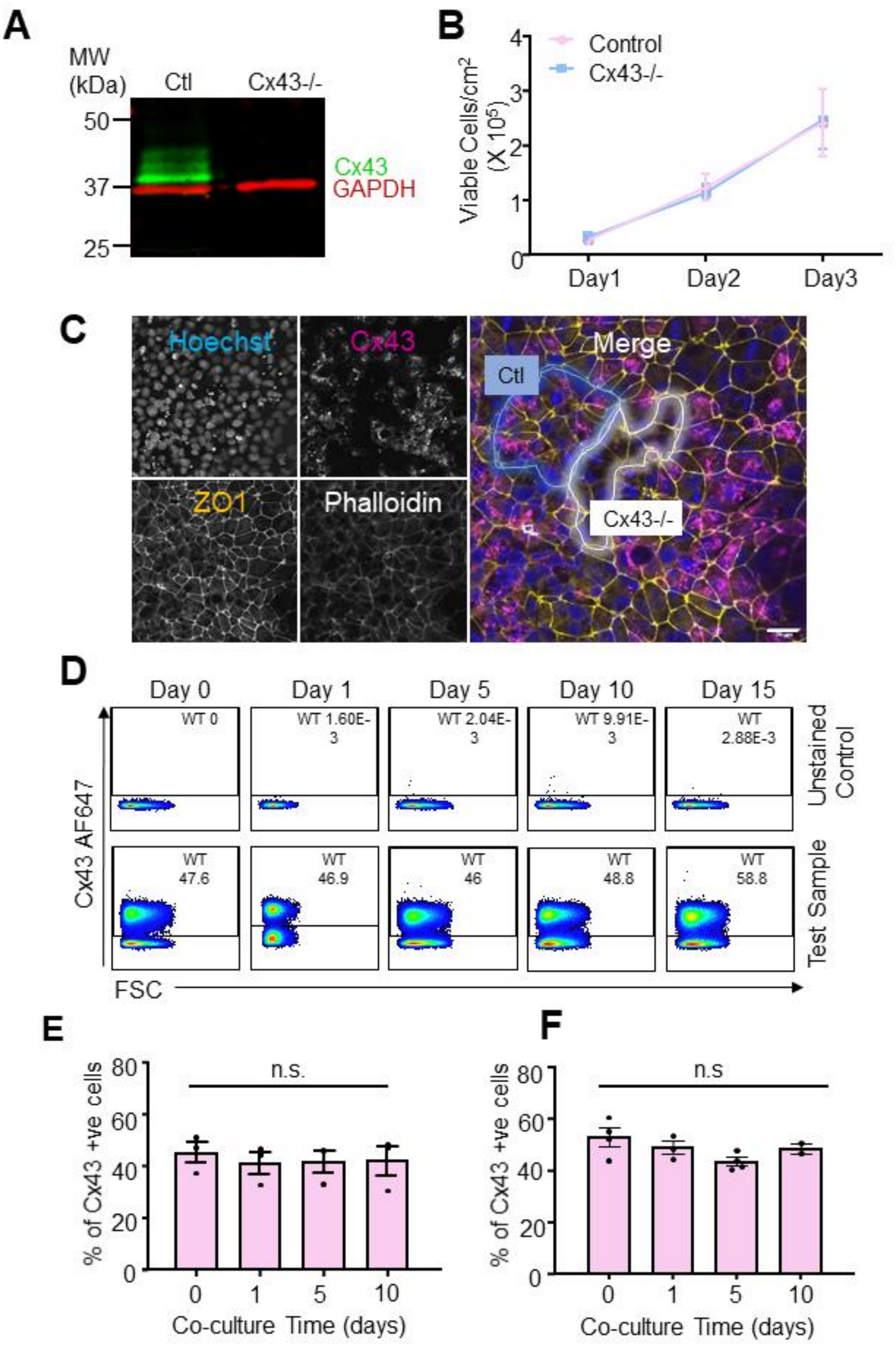
Cx43 knockout iPSCs exhibit similar proliferation to wild type. **(A)** Western blot of Cx43 (Green) and GAPDH (Red) in control (Ctl) and *GJA1-/-* (encoding for Cx43) iPSCs. **(B)** Proliferation rate of control and Cx43-deficient iPSCs grown separately. **(C)** Immunofluorescence of control and Cx43-deficient cells in co-culture. Nuclei (Hoechst, Blue), ZO1 (Yellow), Cx43 (magenta). Cx43 positive control cells are circled in blue and Cx43-deficient cells are circled in white. **(D)** Flow cytometry reveals the proportion of Cx43 positive control cells in co-culture from day 0-15. **(E)** Quantification of the proportion of Cx43 positive control cells/total cells in co-culture conditions when plated at 3.5*10^4^ cells/cm^2^ on day 0. **(F)** Quantification of the proportion of Cx43 positive control cells/total cells in co-culture conditions when plated at 7*10^4^ cells/cm^2^ on day 0. Data represent the mean ± SEM for 3 independent experiments; statistical analysis was performed by one-way ANOVA test followed by Tukey’s multiple comparisons test.

Carbenoxolone (CBX) is a broad-spectrum GJ blocker that has been shown to block GJIC in a variety of cell and tissue types ^14^. Although CBX is widely tolerated across most cell and tissue types, previous results from our lab demonstrated that 24 hours of CBX treatment induced iPSC apoptosis ^15^. To assess whether Cx43-deficient iPSCs respond differently to CBX-induced apoptosis, wild-type and Cx43 knockout iPSCs were fixed at time points from one to four hours of CBX exposure and immunofluorescently labeled for cleaved caspase 3 (CC3) (**Figure 2**). Increasing amounts of CC3 labelling became apparent after one hour of CBX-treatment, with similar CC3 activation results between the control and Cx43 knockout iPSCs (**Figure 2B**). Approximately 2.2 ± 0.3% of untreated control cells showed CC3 activation. After 1 hour of exposure to CBX, this increased to 12.9 ± 2.0% CC3 activation, 33.8 ± 5.5% after 2 hours, and 42.0 ± 21.3% CC3 activation after 4 hours. Meanwhile, untreated Cx43 knockout iPSCs exhibited 1.2 ± 0.4% CC3 activation, which increased to 12.2 ± 5.4% after 1hour, 38.7 ± 8.5% after 2 hours, and 39.5 ± 17.1% CC3 activation after 4 hours of CBX treatment. Therefore, within 4 hours of CBX treatment, approximately 40% of our human iPSC culture showed signs of apoptosis, independent of Cx43 expression. These results indicate that Cx43 gene ablation has little impact on iPSC proliferation or CBX-induced apoptosis.

**Figure 2.**
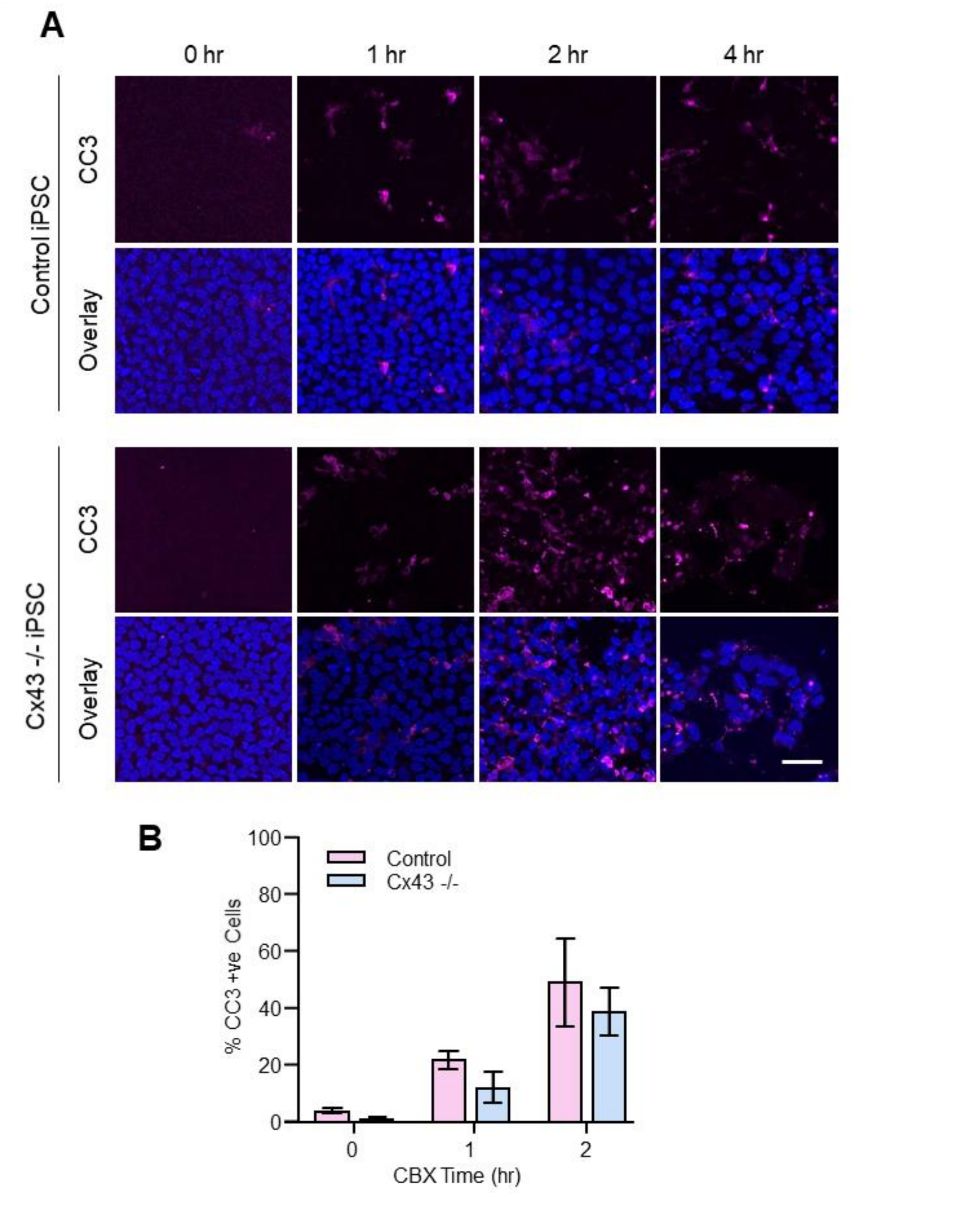
Cx43-deficient iPSCs undergo CBX-induced apoptosis at similar rates to control. **(A)** Representative immunofluorescent confocal micrographs and **(B)** Quantification of cleaved caspase 3 (CC3, magenta) activation in iPSCs during a 4-hour CBX treatment. Nuclei (DAPI, blue). Scale bar = 50 μm.

### Carbenoxolone blocks gap junctional intercellular communication in 5 minutes

The first step to understanding how GJIC contributes to iPSC health and survival was determining how quickly CBX was able to inhibit GJIC. Thus, iPSCs were treated with 100 µM CBX for 0, 5, 10 and 15 minutes and gap junctional intercellular communication was assessed using scrape loading dye transfer of the gap junction-permeable dye Lucifer Yellow (**Figure 3**). In the absence of CBX treatment, Lucifer Yellow transferred from the iPSC scratch site across intact neighboring cells for 60.59 ± 5.45 µm, or approximately 4-5 cells (**Figure 3B**). However, after only 5 minutes of CBX treatment, the migration of the Lucifer Yellow dye was significantly decreased to 15.84 ± 5.72 μm, indicating a nearly complete abolishment of GJIC. Indeed, up to 15 mins of CBX treatment restricted Lucifer Yellow dye transfer to only 11.49 ± 0.54 μm. Meanwhile, the negative control dye sulfo-dextran rhodamine B was not permeabilize beyond the broken cells at the scratch site. These results indicate that CBX can block GJIC in iPSCs within 5 minutes.

**Figure 3.**
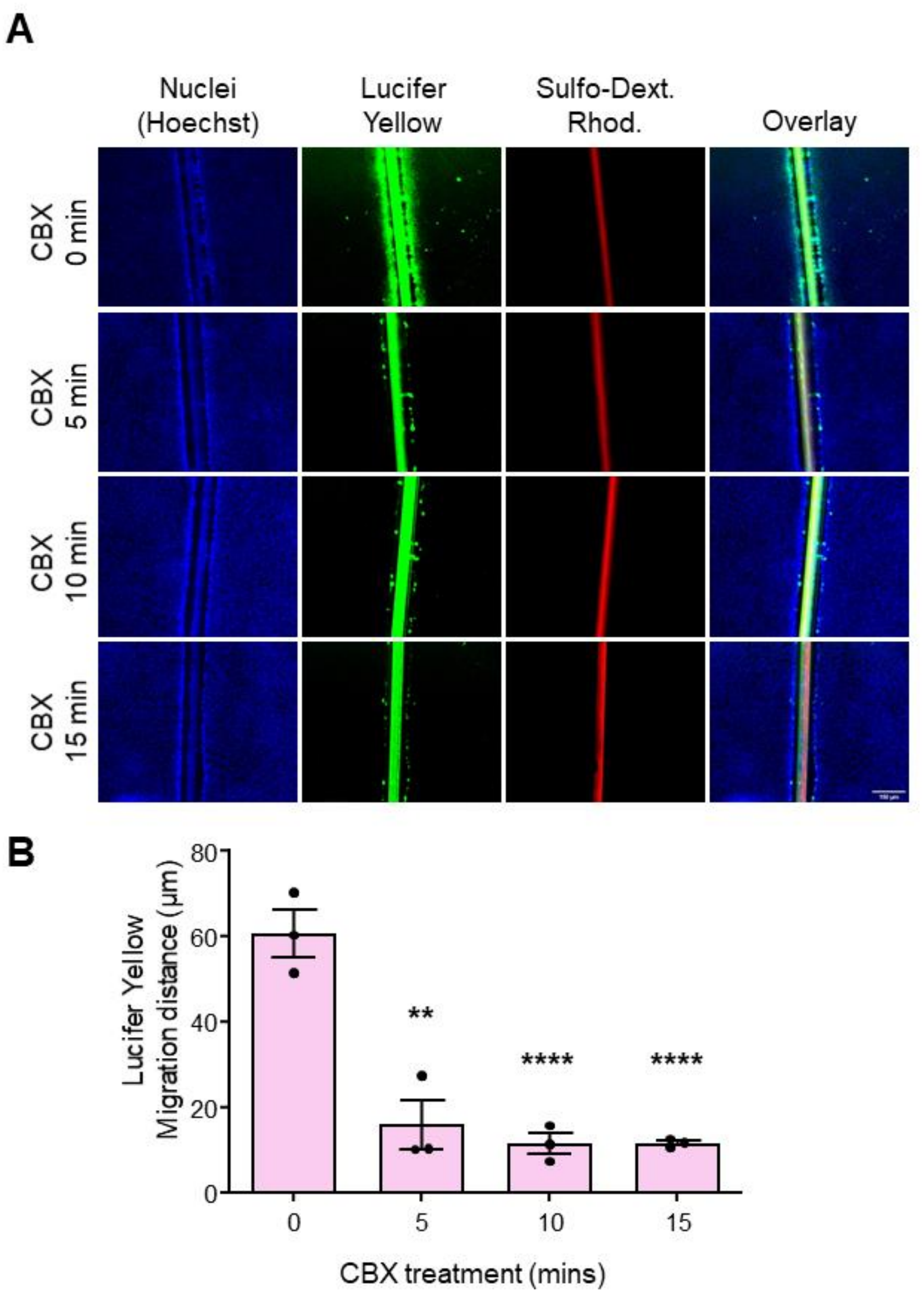
Carbenoxolone inhibits iPSC gap junctional intercellular communication within 5 minutes. **(A)** Representative widefield fluorescent micrographs of Lucifer Yellow dye migration. iPSC colonies were scratched and incubated with Lucifer Yellow (gap junction-permeable) (green) and sulfo-dextran rhodamine B (gap junction-impermeable) (red) for 10 minutes. Scale bar: 150 μm. **(B)** Quantification of Lucifer Yellow transfer into iPSC colony. Data represent the mean ± SEM for 3 independent experiments of 5 fields of view each; statistical analysis was performed by one-way ANOVA followed by a Tukey’s multiple comparisons test; **, p < 0.01; ****, p < 0.0001 compared to untreated cells.

### GJIC suppression induces iPSC apoptosis

Now that we had learned that GJIC is blocked after only 5 minutes of CBX treatment, we investigated how quickly CBX initiated the pro-apoptotic program in iPSCs. The results from Figure 2 indicated that CBX initiated iPSC apoptosis within one hour, so we treated iPSCs with 100 µM CBX for 0-60 mins, and assessed cell apoptosis using cleaved caspase-3 (CC3) immunofluorescence (**Figure 4**). Expression of CC3 was very low in untreated iPSCs, measuring at only 4.83 ± 1.81% of cells imaged. However, after CBX treatment, there was a gradual elevation in CC3 expression. Notably, after 40 mins of CBX treatment, there was a significant upregulation of CC3 expression, with the percentage of cells expressing CC3 reaching 16.02 ± 1.39%. After 60 minutes of treatment, the percentage of cells expressing CC3 further increased to 24.91 ± 1.38% (**Figure 4B)**. Thus, we concluded that CBX initiates iPSC apoptosis within 40 minutes to 1 hour of treatment.

**Figure 4.**
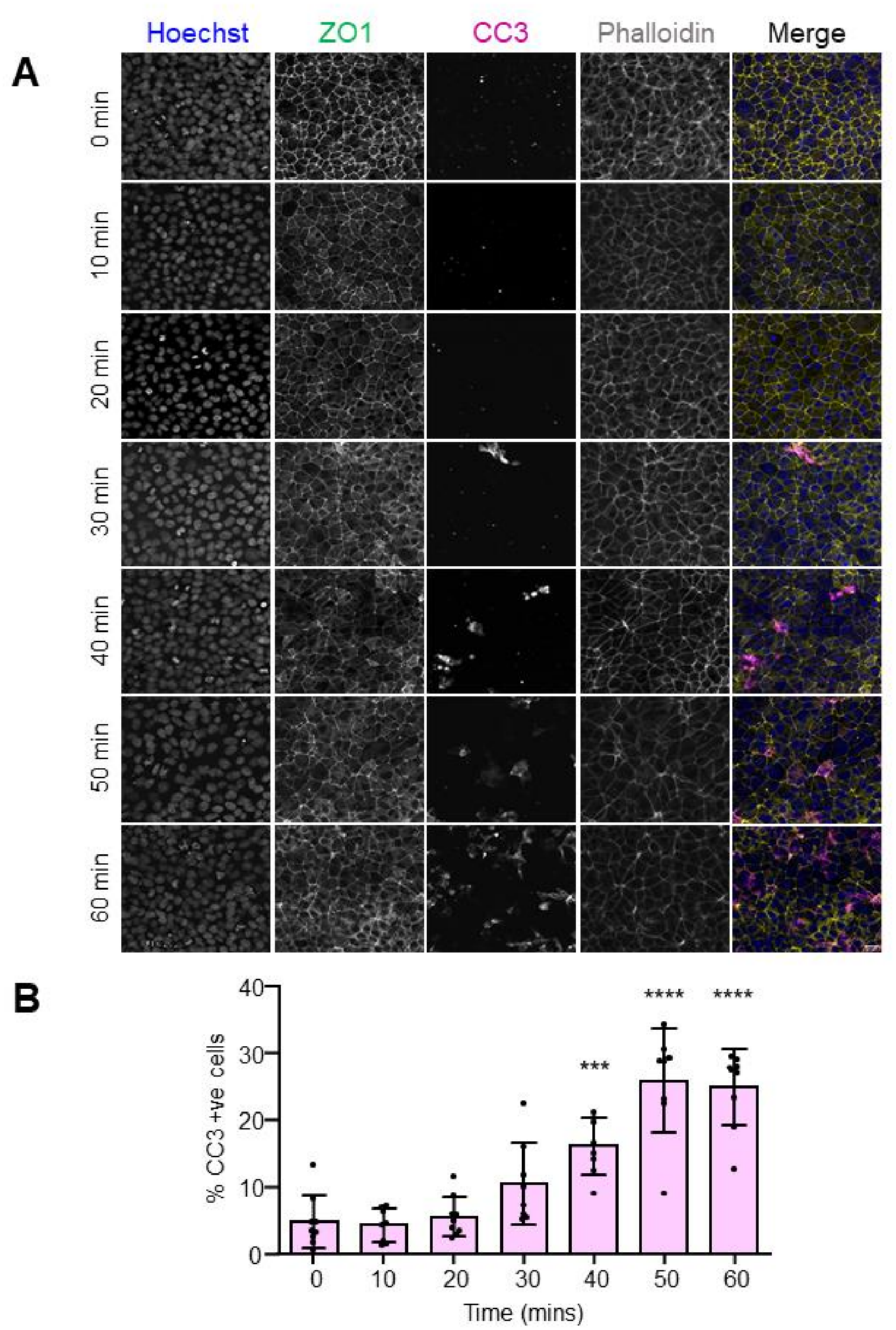
Carbenoxolone initiates iPSC apoptosis within 40 minutes of treatment. iPSCs were treated with 100 μM of the broad-spectrum gap junction blocker, carbenoxolone (CBX) for 0, 10, 20, 30, 40, 50 or 60 min. **(A)** Representative immunofluorescence confocal micrographs of nuclei (Hoechst, Blue), ZO1 (Yellow), cleaved caspase 3 (magenta) and actin (Phalloidin, White). Scale bar: 20 μm. **(B)** Percentage of cells expressing cleaved caspase-3 at different duration (0-60 min). Data represent the mean ± SEM for 3 independent experiments; statistical analysis was performed by one-way ANOVA followed by a Tukey’s multiple comparisons test; **, p < 0.01; ****, p < 0.0001 compared to untreated cells.

### Cx43 expression decreases upon GJIC inhibition

Because blocking GJIC induced iPSC apoptosis so quickly, we next investigated the impact of CBX on Cx43 expression and subcellular localization. Western blot demonstrated a significant downregulation of Cx43 in CBX-treated cells (**Figure 5A, B**). Indeed, after one hour of CBX treatment, Cx43 expression was reduced to 75.1 ± 11.9% of the initial control Cx43 intensity. After two hours, Cx43 was down to 59.2 ± 15.6%, after three hours, 39.2 ± 5.7%, after four hours, 26.0 ± 10.3%, and after five hours only 16.6 ± 12.0% of the initial Cx43 expression remained (**Figure 5A, B**). Immunofluorescence confocal imaging of untreated iPSCs illustrates that Cx43 is localized throughout the cell, including in gap junction plaques at the cell surface (overlapping with ZO-1 and phalloidin) as well as a large intracellular pool of Cx43 (**Figure 5C**). Within 2h of CBX treatment, we observed approximately 56.16 ± 4.47 % drop in total Cx43 fluorescence intensity and approximately 49.93 ± 3.89 % after 4h CBX treatment compared to untreated control (**Figure 5D, Supplemental Video 1**). Taken together, these results indicate that carbenoxolone blocks gap junctional intercellular communication within 5 minutes, followed by the onset of apoptosis within 40 minutes and a concomitant decrease in Cx43 protein expression.

**Figure 5.**
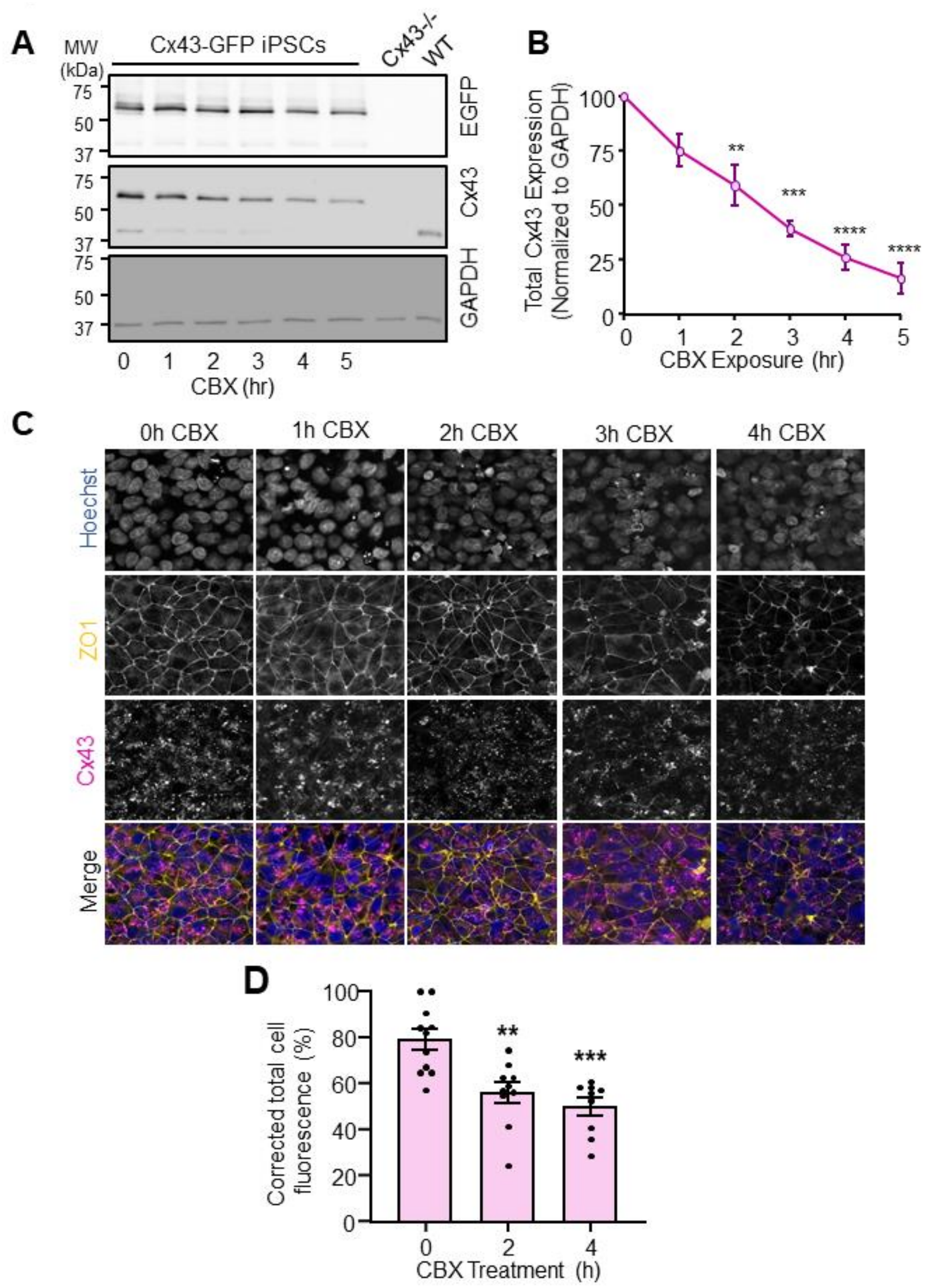
Carbenoxolone treatment triggers a reduction in Cx43 expression. iPSCs were treated with 100 μM of the broad-spectrum gap junction blocker, carbenoxolone (CBX) for the indicated timepoints. **(A)** Representative Western blot and **(B)** densitometric analysis of Cx43 protein expression following CBX treatment. Samples were normalized to the loading control GAPDH. **(C)** Immunofluorescence confocal microscopy of nuclei (Hoechst, Blue), ZO1 (Yellow), Cx43 (magenta). Scale bar: 20μm. **(D)** Quantification of total Cx43 fluorescence intensity of CBX-treated iPSCs. Data represent the mean ± SEM for 3 independent experiments of 3 fields of view each; statistical analysis was performed by one-way ANOVA test followed by Tukey’s multiple comparisons test. **, p < 0.01; ***, p < 0.001; ***, p < 0.0001; ****, p < 0.00001 compared to untreated cells.

### Cx43 interacts with other junctional proteins in iPSCs

Previous research has shown that Cx43 can interact with various junctional proteins, including adherens proteins (N-cadherin, β-catenin, and p120), desmosomal proteins (Desmocollin-2a and plakophilin), and tight junctional proteins (Claudin 5, ZO-1, ZO-2, and occludin) in different cell types^16^. However, it remains unclear whether Cx43 interacts with any of these junctional proteins in iPSCs or if other junctional proteins might play a role in CBX-induced iPSC apoptosis. To address this question, we investigated the protein-protein interactions involving Cx43 in iPSCs using immunofluorescence, Western blot and co-immunoprecipitation techniques. We examined E-cadherin, β-catenin, DSG2 and CLDN6 because these proteins have previously been reported to be expressed in iPSCs^17,18^. The immunofluorescence images revealed that E-cadherin, β-catenin, and DSG2 were all localized to the cell periphery of iPSCs (**Figure 6A**). In contrast, CLDN6 was observed to be primarily intracellular rather than expressed on the cell membrane (**Figure 6A**). In cells in culture, Cx43 can be found both at the plasma membrane as well as in intracellular pools. Indeed, we were able to identify regions of co-localization between Cx43 and each of the other junctional proteins (**Figure 6A**). Moreover, Cx43 knockout iPSCs exhibited significantly elevated β-catenin protein expression (**Figure 6B, C**). Finally, while Cx43 failed to co-immunoprecipitate with either β-catenin or E-cadherin in iPSCs, CLDN6 was successfully co-immunoprecipitated with Cx43 (**Figure 6D**).

**Figure 6.**
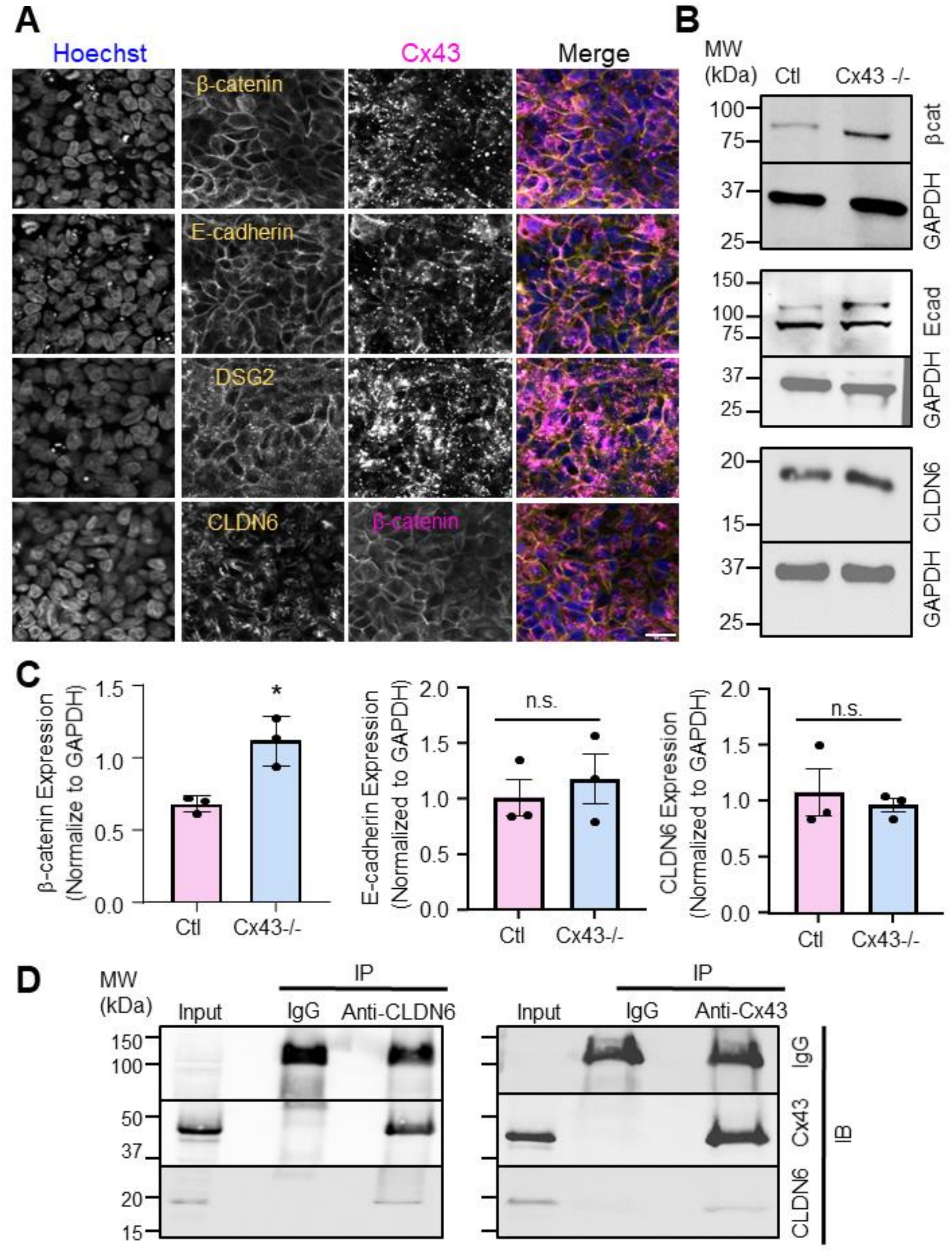
Cx43 interacts with the tight junction protein CLDN6. **(A)** Immunofluorescence confocal microscopy of wild type iPSCs. Nuclei (Hoechst, Blue), β-catenin, E-cadherin, DSG2 and CLDN6 (Yellow), Cx43 and β-catenin (magenta). Scale bar: 20μm **(B)** Representative Western blot and **(C)** densitometric analysis of β-catenin, E-cadherin, DSG2 and CLDN6 in wild type and Cx43-deficient iPSCs. Data represent the mean ± SEM for 3 independent experiments; statistical analysis was performed by Students T-test. *, p < 0.05; ns = not significant. **(D)** Co-immunoprecipitation analyses on the interaction between CLDN6 and Cx43.

To investigate the impact of Cx43 deficiency on the localization of other junction proteins, we conducted a comparative analysis between control and Cx43-deficient iPSCs. Immunofluorescence confocal imaging indicated that both control and Cx43-deficient cells exhibit similar localization patterns of β-catenin, E-cadherin, DSG2 and CLDN6 proteins, (**Figure 7Ai-Di**). These findings suggest that the absence of Cx43 does not grossly impact the localization of β-catenin, E-cadherin, DSG2, or CLDN6 proteins in iPSCs. Similarly, qPCR analysis of CBX-treated iPSCs showed no change in the gene expression of any of these targets, indicating that while Cx43 may associate with other junctional proteins in iPSCs, these associations are not involved in CBX-induced iPSC apoptosis (**Figure 7Aii-Dii**).

**Figure 7.**
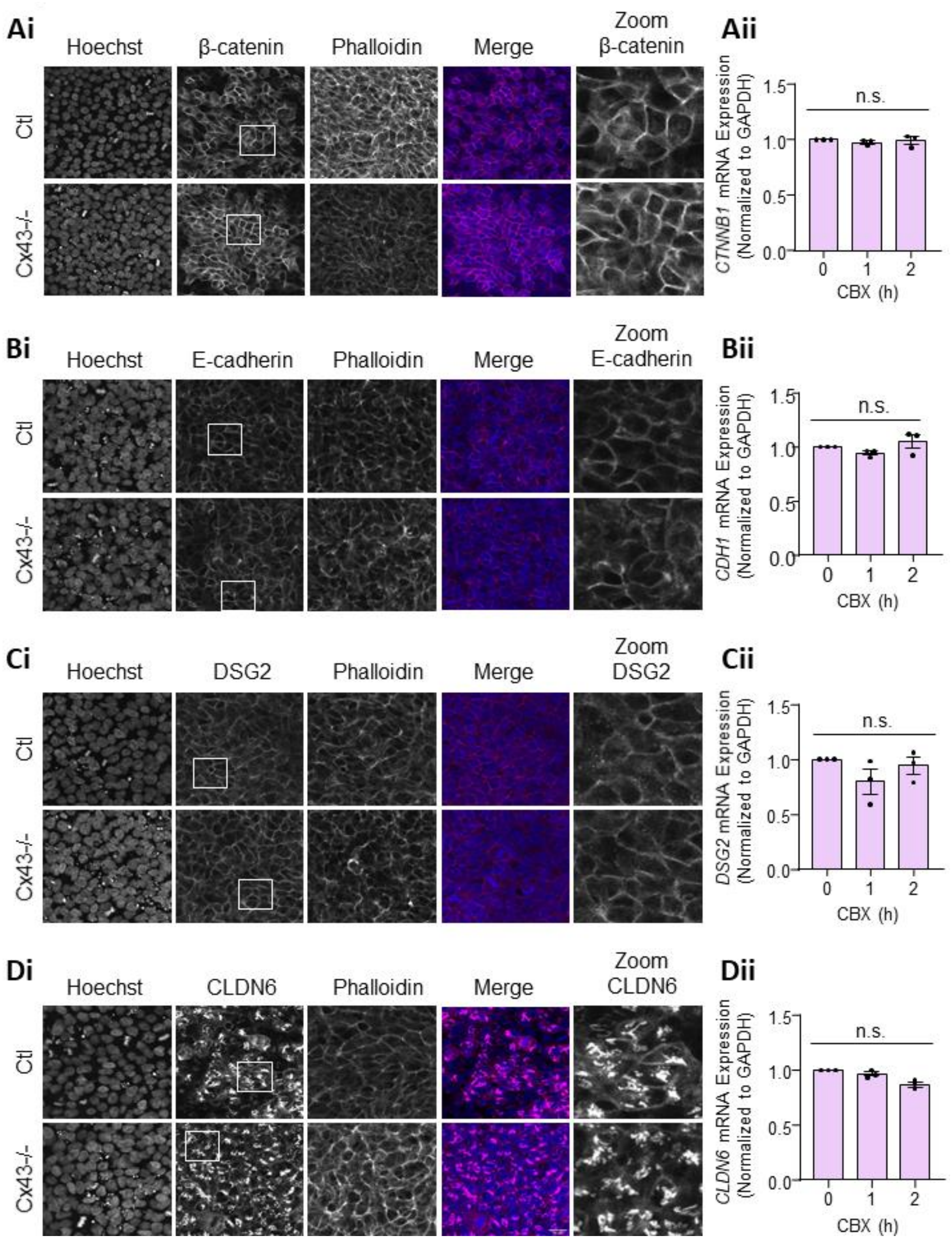
Other junctional proteins normally localized in Cx43-deficient iPSCs. (Ai-Di) Immunofluorescence confocal microscopy of nuclei (Hoechst, Blue) and comparison of **(Ai)** β-catenin (magenta), **(Bi)** E-cadherin (magenta), **(Ci)** DSG2 (magenta), and **(Di)** CLDN6 (magenta) between control and Cx43-/- iPSCs. The zoomed in area is indicated by a white rectangular box. Scale bar: 20μm. **(Aii-Dii)** Quantitative RT-PCR (qPCR) analysis of CBX-treated iPSCs (0-2h). **(Aii)** *CTNNBI* (encoding for β-catenin), **(Bii)** *CDH1* (encoding for E-cadherin), **(Cii)** *DSG2* and **(Dii)** *CLDN6* with CBX treatment. Data represent the mean ± SEM for 3 independent experiments; statistical analysis was performed by one-way ANOVA test followed by Tukey’s multiple comparisons test. ns = not significant.

### Select connexins are upregulated during apoptosis

There are 21 different connexin (Cx) isoforms in humans, differentially expressed across cell and tissue types. Although Cx43 is the highest expressed connexin isoform in iPSCs, our results to date have indicated that Cx43 has little impact in iPSC proliferation, CBX-induced apoptosis or cell competition. Thus, we chose to evaluate whether other Cx isoforms may contribute to iPSC competition and apoptosis. Cells were treated with CBX for 0-2 hours, and the mRNA expression of 12 Cxs previously reported to be expressed in stem cells was examined by qPCR (**Figure 8**). Interestingly, although we found evidence that Cx43 protein abundance was decreased during CBX treatment, there was no significant change in the Cx43 mRNA abundance. However, after 2 hours of GJIC blockage, the mRNA of 8 other connexin isoforms were significantly upregulated. The mRNA expression of Cx26 was elevated 2.483 ± 0.503 fold, Cx30.3 was 1.938 ± 0.016 fold, Cx31 was 2.594 ± 1.078 fold, Cx32 was 2.985 ± 1.24 fold, Cx36 was 2.71 ± 1.295 fold, Cx37 was 1.691 ± 0.383 fold, and Cx62 was 2.157 ± 0.647 fold higher compared to cells without GJ blockage. Considering that CBX-induced GJIC blockage is detrimental to cells, the upregulation of these 8 Cxs may act to either rescue the cells or to hasten cell death through the spread of pro-apoptotic signals.

**Figure 8.**
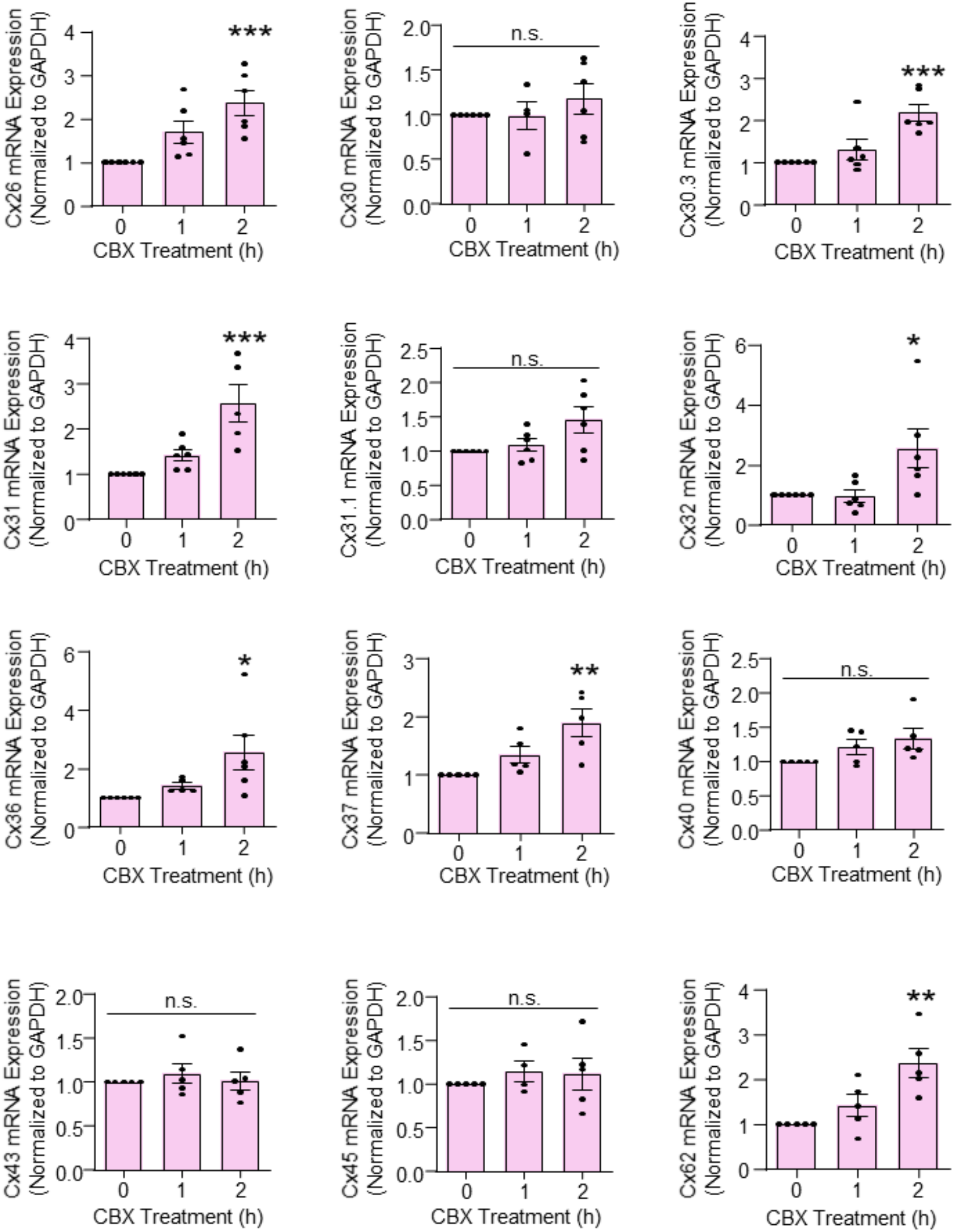
Several Connexin isoforms are upregulated during carbenoxolone treatment. Quantitative RT-PCR (RT-qPCR) analysis of 12 of the 21 human connexin mRNA extracted from iPSCs treated with gap junction blocker, CBX for different duration (0-2h). Data represent the mean ± SEM for 5 independent experiments; n.s. no significant, *p < 0.05, **p < 0.01, ***p < 0.001 compared to untreated control cells.

## Discussion

Despite CBX being an FDA-approved drug for treating gastric ulcers, and non-toxic to many cell types, our previous studies demonstrated that CBX treatment is lethal to human iPSCs^8^. Here we expand on this observation and find decreased Cx43 protein expression in response to pharmacological GJIC blockage and subsequent iPSC apoptosis. Interestingly, while Cx43 was downregulated in carbenoxolone-treated iPSCs, several other connexin mRNA species were upregulated. Immunofluorescence confocal microscopy and co-immunoprecipitation to demonstrate an interaction between Cx43 and other key junction proteins in iPSCs.

Previous reports have highlighted the importance of GJIC in maintaining cell homeostasis, regulating the cell cycle, including cell growth, differentiation and death, and coordinating cell-cell electrical coupling^4^. For example, Cx45 and Cx43 are both upregulated during iPSC reprogramming from fibroblasts and siRNA knockdown of either connexin isoform significantly impedes reprogramming efficiency^7,19^.

The absence of Cx43 had no discernible impact on cell proliferation, as both cell lines displayed similar growth patterns when cultured alone and when co-cultured with each other. One possible explanation for the lack of cellular competition among Cx43-deficient cells could be compensation by other connexin isoforms. There are several different connexin isoforms expressed in iPSCs that each form channels with different pore sizes and selectivity. For example, while we found that Cx43 protein abundance decreased during CBX-induced iPSC apoptosis, the mRNA of several other connexin isoforms was increased. These upregulated connexins include Cx26 and Cx32, each of which are implicated in cell survival and apoptosis^20,21,22^. Downregulation of Cx26, Cx32, or Cx43, have all been shown to reduce cell death induced by oxygen/glucose deprivation^20^. Indeed, akin to Cx43, Cx26 and Cx32 also serve anti-tumor functions, with Cx26 knockout leading to increased breast tumors, and Cx32 knockout resulting in increased tumors in various organs^23^. Hence, it is possible that Cx43 alone may not play a critical role in iPSC growth or apoptosis.

Cellular junctions are vital for facilitating communication between cells and maintaining tissue integrity. They play crucial roles in preserving cell and tissue polarity, enabling cell-cell communication, and facilitating interactions between cells and the extracellular matrix^2^. As previously mentioned, Cx43 interacts with multiple junction proteins in different cell and tissue types. These interactions include adherens junctional proteins (such as N-cadherin, β-catenin, and p120), desmosomal proteins (like Desmocollin-2a and plakophilin), and tight junctional proteins (including Claudin 5, ZO-1, ZO-2, and occludin)^16^. These interactions have been shown to be crucial for various aspects of Cx assembly, trafficking, turnover, and channel gating. Given that the interaction between Cx43 and other junction proteins has been shown to regulating cell survival and proliferation in other cell types, and considering that previous reports indicate that the most significantly downregulated genes in “winner” stem cells tend to be associated with tight junctions and adherens junctions^24^, we explored whether Cx43 interacted with other major junctional proteins in iPSCs. E-cadherin, β-catenin, and DSG2 exhibit membrane localization patterns in iPSCs. However, CLDN6 showed distinct localization, being observed intracellularly rather than at the cell membrane. Co-immunoprecipitation revealed a physical interaction between CLDN6 and Cx43. While others have demonstrated interactions between Cx43 and different CLDN species^16,25^, to our knowledge, this is the first report of an interaction between Cx43 and CLDN6. Among the 26 CLDNs in humans, CLDN6 stands out as a marker for characterizing PSCs. Studies in mouse stem cells have shown higher expression of *Cldn6* compared to differentiated cells^26^. Similarly, in human PSCs, *CLDN6* expression is nearly 90-fold higher compared to differentiated cells^17^. This highlights the importance of further investigation into Cx43 and CLDN interactions and roles in cellular function and survival. Interestingly, despite literature reports suggesting interactions between β-catenin, E-cadherin, and DSG2 with Cx43, it appears that Cx43 deficiency does not impact the membrane localization of other junction proteins. One possible explanation could be the presence of 21 different connexins in humans, suggesting that the function of Cx43 may be compensated for by other connexin isoforms. For instance, E-cadherin and β-catenin also associate with Cx32 in different cell types^24^. Hence, due to the diversity of junction proteins and their interactions, the absence of Cx43 may not necessarily affect the assembly of other junctions.

In conclusion, we demonstrate that GJIC plays a role in iPSCs survival where GJ blockage can induce cell apoptosis. Notably, we observed a downregulation of Cx43 expression in response to GJIC blockage-induced apoptosis, suggesting a potential survival advantage conferred by Cx43 downregulation. However, co-culturing wild-type and Cx43-/- cells revealed no discernible advantage or disadvantage for either cell line, indicating that iPSC cell competition occurs independently of Cx43. Further analysis using quantitative PCR (qPCR) revealed upregulation of 8 other connexin isoforms during apoptosis, suggesting their potential involvement in iPSC competition. Additionally, our investigation unveiled the co-localization of Cx43 with other junction proteins (β-catenin, E-cadherin, DSG2 and CLDN6) and identified a physical interaction between Cx43 and the tight junction protein CLDN6. Overall, these studies provide foundational insights into the interaction between Cx43 and junction proteins, as well as the mechanisms underlying iPSC cell competition.

## Conflict of Interest

The authors declare that the research was conducted in the absence of any commercial or financial relationships that could be construed as a potential conflict of interest.

## Ethics Statement

The research performed as a part of this study were approved by the Newfoundland and Labrador Human Research Ethics Board # 2018.201. All methods were conducted in accordance with relevant guidelines and regulations.

## Author Contributions

HZ, MZH and HO performed experiments and analyzed the data. RN assisted with CRISPR-Cas9 gene editing. RTF provided technical assistance. JE oversaw the project. All authors reviewed and edited the manuscript.

## Funding

This study was supported by the Natural Sciences and Engineering Research Council of Canada Grant RGPIN-2019-04345 to JE.

## Acknowledgments

We thank Dr. Dale Laird for providing the female control and Cx43-/- iPSCs used in this study.

## Data Availability Statement

The datasets generated during and/or analyzed during the current study are available upon request.

## Notes

### Competing Interest Statement

The authors have declared no competing interest.

